# Independent ppGpp-null alleles and a series of *RSH* mutants generated by multiplex CRISPR in Arabidopsis

**DOI:** 10.64898/2026.12.02.770869

**Authors:** Pascaline Auroy, Clement Detivaud, Yassine Lounis, Johannes Stuttmann, Milena Kulasek, Ben Field

**Affiliations:** Aix-Marseille University, CEA, CNRS, BIAM, LGBP Team, Marseille, France; Aix-Marseille University, CEA, CNRS, BIAM, LEMIRE Team, Marseille, France; Department of Genetics, Faculty of Biological and Veterinary Sciences, Nicolaus Copernicus University Toruń, Toruń, Poland

## Abstract

Guanosine tetraphosphate (ppGpp) is a nucleotide signal that regulates chloroplast activity in plants, where it contributes to growth and development, acclimation to stress, and immunity. ppGpp levels are determined by four chloroplastic RelA SpoT homologue (RSH) enzymes in Arabidopsis: the hydrolase RSH1, the bifunctional synthetases RSH2 and RSH3, and the Ca^2+^-activated synthetase CRSH. Progress in understanding ppGpp function has relied on mutant lines built from T-DNA insertions, in Col-3 or mixed backgrounds. These lines established the main features of the pathway, including that ppGpp can be eliminated in planta, but a T-DNA-free set in a uniform Col-0 background would simplify complementation studies and allow direct comparison with the wild type. Here we describe a set of *RSH* mutants generated by gene editing, principally in Col-0. The set spans all levels of the pathway: three *rsh1* alleles, a *crsh* single mutant, all three synthetase double combinations, and three ppGpp-null *rsh2 rsh3 crsh* triples. Combinations were generated directly rather than by crossing, and most are represented by two or more lines carrying independent alleles, so that allele-specific effects and co-segregating mutations can be excluded. We confirm that the triple mutants lack detectable ppGpp, and show that they mount a weak photosynthetic response to nitrogen limitation, while *rsh1* lines over-respond. Most alleles carry deletions, so the lines are readily genotyped by PCR product size, and the editing constructs allow equivalent mutations to be made in other backgrounds. Together, the lines and constructs provide a resource for dissecting ppGpp signalling in plants, from the function of the nucleotide itself to the contributions of individual RSH enzymes.

## Introduction

The nucleotides guanosine tetraphosphate (ppGpp) and guanosine pentaphosphate (pppGpp), collectively referred to as (p)ppGpp, are regulators of metabolic activity in bacteria and chloroplasts. (p)ppGpp accumulation in response to nutrient starvation led to the alternative name alarmone. In bacteria, where (p)ppGpp signalling is well characterised, (p)ppGpp binds directly to proteins involved in transcription, translation and nucleotide metabolism, slowing growth and promoting acclimation responses (Irving *et al*., 2021). In plants, where ppGpp is the predominant form and pppGpp is rarely detected, ppGpp is emerging as an important regulator of chloroplast activity. ppGpp contributes to growth and development (Sugliani *et al*., 2016; Turkan *et al*., 2024), to acclimation to stresses such as nitrogen limitation and excess light (Maekawa *et al*., 2015; Honoki *et al*., 2018; Romand *et al*., 2022; Li *et al*., 2022; Inazu *et al*., 2024), and to plant immunity (Abdelkefi *et al*., 2018; Qiu *et al*., 2023; Aballay *et al*., 2026).

RelA SpoT homologue (RSH) enzymes are the principal regulators of (p)ppGpp levels in bacteria and plants. They carry a synthetase domain, a hydrolase domain, or both, so a given RSH can make (p)ppGpp, break it down, or do both. Land plants possess three major families of nuclear-encoded, chloroplast-targeted RSH: RSH1, RSH2/3 and CRSH (Ito *et al*., 2017; Avilan *et al*., 2019). In Arabidopsis, these are encoded by four genes: *RSH1, RSH2, RSH3* and *CRSH*. RSH1 has an active hydrolase domain but an inactive synthetase domain, and acts as the major ppGpp hydrolase, keeping ppGpp low under standard conditions and limiting its accumulation during stress (Sugliani *et al*., 2016; Romand *et al*., 2022; D’Alessandro *et al*., 2024), a role that appears to be conserved in rice (Li *et al*., 2022). RSH2 and RSH3 are closely related bifunctional enzymes that share 86% amino acid identity over the mature protein, after removal of the predicted ∼160-residue chloroplast transit peptide (D’Alessandro *et al*., 2024). RSH2 and RSH3 provide the majority of ppGpp synthetase activity in the light (Maekawa *et al*., 2015; Sugliani *et al*., 2016), and their hydrolase activity restricts ppGpp accumulation in the dark (Ono *et al*., 2020). Finally, CRSH lacks hydrolase activity and is a Ca^2+^-activated ppGpp synthetase, an activation that is likely mediated by its C-terminal EF-hand motifs (Tozawa *et al*., 2007; Ono *et al*., 2020). Despite this relatively clear picture of ppGpp metabolism, the downstream consequences of ppGpp accumulation remain poorly defined, and the specific contributions of individual RSH enzymes to plant growth and stress responses are only partly resolved.

Much of what is known about ppGpp in plants rests on Arabidopsis lines with altered ppGpp levels, yet the community still lacks a well-controlled set of lines for manipulating ppGpp and assigning RSH function. Several low-ppGpp lines have been described, including *rsh1 rsh2 rsh3* T-DNA insertion triple mutants combined with a *CRSH* knockdown, and plants overexpressing ppGpp hydrolases, both of which we described previously (Sugliani *et al*., 2016). More recently, a ppGpp-null line, in which all four RSH genes are disrupted, established that ppGpp can be eliminated in planta (Inazu *et al*., 2024). Our earlier mutants were built from SAIL insertion alleles and are therefore in the Col-3 *qrt1* background, while the *rsh* quadruple combines GABI and SAIL alleles and so carries a mixed Col-0/Col-3 background. A complementary set of genome-edited lines in Col-0 would extend what is possible. Without T-DNA insertions, all selection markers would remain available and introduced transgenes would not be exposed to T-DNA-associated silencing, simplifying complementation and reporter studies, while a uniform background would allow direct comparison with the wild type and with the many existing Col-0 resources. Independent alleles would also allow allele-specific effects and co-segregating mutations to be excluded, and intermediate mutant combinations would allow the contributions of individual RSH enzymes to be resolved.

Here we describe a set of CRISPR-generated *rsh* mutants principally in the Col-0 background, including ppGpp-null mutants, a series of ppGpp synthetase double mutants, a *crsh* mutant, and a series of independent *rsh1* hydrolase mutants. Each gene was targeted with multiple guide RNAs, which favoured the creation of deletions, allowing many alleles to be genotyped by a simple shift in PCR product size. Most of the resulting alleles introduce premature stop codons early in the coding sequence. Mutant combinations were generated directly rather than by crossing, so that each carries an independent set of alleles. We validate key lines by direct ppGpp measurement and by nitrogen-limitation assays. We also provide the editing constructs, which allow equivalent mutations to be generated in other backgrounds of interest.

## Results

### Creation of independent ppGpp-null *rsh23c* lines

We chose to generate new ppGpp-null lines in the Col-0 accession, which is widely used as the wild type line in genetic studies on Arabidopsis. To do this, we used a modified version of a previously described multiplex CRISPR Cas9 approach (Ursache *et al*., 2021) to target each of the three ppGpp synthetase genes, *RSH2, RSH3* and *CRSH* (Fig. 1A). We used an intronised Cas9 (*zCas9i*) (Grützner *et al*., 2021) driven by the egg-cell specific promoter pEC1.2 (Wang *et al*., 2015) and a seed fluorescence transformation marker. Three guide RNAs were selected for *RSH2* and *RSH3* and two for *CRSH*, the majority targeting the N-terminal region which contains the chloroplast transit peptide. The use of multiple guides in CRISPR editing strategies promotes the generation of small deletions (Ordon *et al*., 2017). We were therefore able to select plants with *RSH2* and *RSH3* mutations by size differences in PCR products from the first generation of transgenic plants. *CRSH* mutations were then identified in *rsh2 rsh3* mutants by sequencing. Homozygous mutants were identified and each allele sequenced in subsequent generations. In this way we obtained two independent *rsh2 rsh3 crsh* (*rsh23c*) lines, *rsh23c-1* and *rsh23c-2* (Fig. 1B, Table 1). An additional mutant, *rsh23c-3*, was created in the Col-3 background by CRISPR mutation of *CRSH* in a previously described *rsh2 rsh3* SAIL T-DNA double mutant (*rsh23-1*) (Sugliani *et al*., 2016).

**Figure 1.**
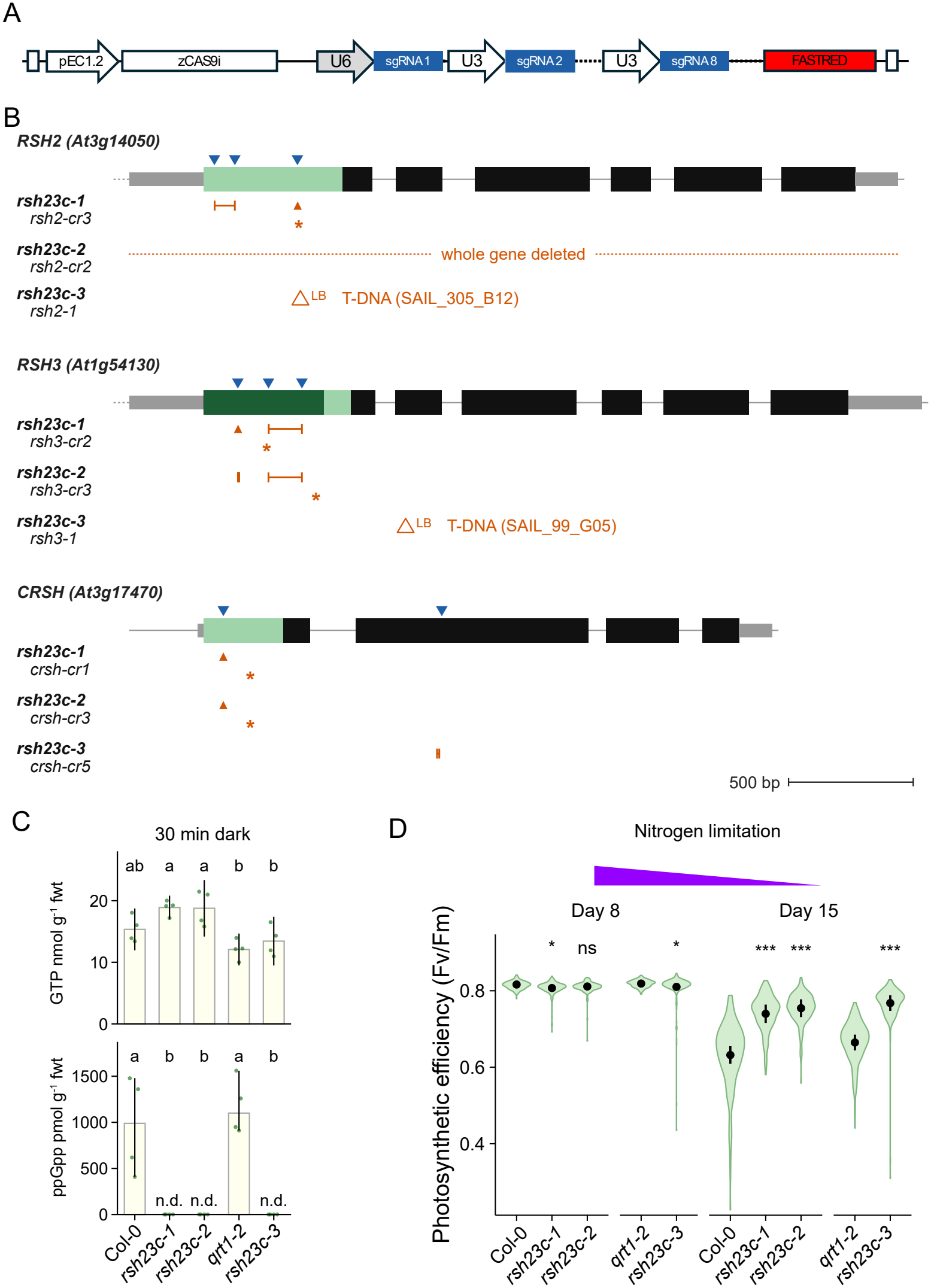
Generation of independent ppGpp-null lines by multiplex CRISPR–Cas9 editing of *RSH2, RSH3* and *CRSH*. (A) Editing T-DNA: intron-containing Cas9 (zCas9i) under the egg cell-specific *EC1*.*2* promoter, eight sgRNAs under *AtU6* (U6) and *AtU3* (U3) promoters, and the FAST-Red seed fluorescence marker. (B) Gene models of *RSH2* (At3g14050), *RSH3* (At1g54130) and *CRSH* (At3g17470), with the alleles of the three triple mutants (*rsh23c-1, rsh23c-2, rsh23c-3*) beneath each gene. Black boxes, exons; grey boxes, UTRs; lines, introns; green, region encoding the N-terminal extension (dark green, experimentally determined chloroplast transit peptide of RSH3); blue arrowheads, sgRNA target sites; orange arrowheads, insertions; orange bars, deletions; asterisks, premature stop codons. Allele sequences are given in Table S1 and the source data. (C) GTP and ppGpp in rosettes of 4-week-old plants after 30 min of darkness (mean ± 95% CI, n = 4). Genotypes sharing a letter are not significantly different (P < 0.05; GTP, ANOVA and Tukey’s HSD; ppGpp, Kruskal–Wallis and Dunn’s test with Benjamini–Hochberg adjustment). n.d., not detected. (D) Fv/Fm after 8 and 15 days on nitrogen-limited medium. Violins show individual plants (n = 160–245 per genotype and day, three or four independent experiments); black symbols, model-estimated means ± 95% CI. Asterisks, difference from the parental line on the same day (Col-0 for *rsh23c-1* and *rsh23c-2*; *qrt1-2* for *rsh23c-3*; Dunnett-adjusted): ns, not significant; *P < 0.05; **P < 0.01; ***P < 0.001

**Table 1.** Arabidopsis *rsh* mutant lines.

| **Line** | **Background** | **Cas9** | ***RSH1*** | ***RSH2*** | ***RSH3*** | ***CRSH*** | **ppGpp** | ***F<sub>v</sub>*/*F<sub>m</sub>* (−N)** |
|---|---|---|---|---|---|---|---|---|
| **Triple mutants** |  |  |  |  |  |  |  |  |
| ***rsh23c-1*** | Col-0 | − | WT | *rsh2-cr3* | *rsh3-cr2* | *crsh-cr1* | n.d. | weak |
| ***rsh23c-2*** | Col-0 | + | WT | *rsh2-cr2* | *rsh3-cr3* | *crsh-cr3* | n.d. | weak |
| ***rsh23c-3*** | Col-3 *qrt1-2* | − | WT | *rsh2-1* | *rsh3-1* | *crsh-cr5* | n.d. | weak |
| **Double mutants** |  |  |  |  |  |  |  |  |
| ***rsh23-1***<sup>*a*</sup> | Col-3 *qrt1-2* | − | WT | *rsh2-1* | *rsh3-1* | WT |  |  |
| ***rsh23-2*** | Col-0 | − | WT | *rsh2-cr4* | *rsh3-cr4* | WT |  |  |
| ***rsh23-3*** | Col-0 | − | WT | *rsh2-cr2* | *rsh3-cr5* | WT |  |  |
| ***rsh2c-1*** | Col-0 | − | WT | *rsh2-cr13* | WT | *crsh-cr15* |  |  |
| ***rsh2c-2*** | Col-0 | − | WT | *rsh2-cr14* | WT | *crsh-cr16* |  |  |
| ***rsh3c-1*** | Col-0 | − | WT | WT | *rsh3-cr13* | *crsh-cr17* |  |  |
| ***rsh1* single mutants** |  |  |  |  |  |  |  |  |
| ***rsh1-1***<sup>*a*</sup> | Col-3 *qrt1-2* | − | *rsh1-1* | WT | WT | WT | + | strong |
| ***rsh1-cr1*** | Col-0 | − | *rsh1-cr1* | WT | WT | WT |  | strong (as *rsh1-1*) |
| ***rsh1-cr2*** | Col-0 | − | *rsh1-cr2* | WT | WT | WT |  | strong (as *rsh1-1*) |
| ***rsh1-cr3*** | Col-0 | − | *rsh1-cr3* | WT | WT | WT |  | strong (as *rsh1-1*) |
| ***crsh* single mutant** |  |  |  |  |  |  |  |  |
| ***crsh-cr4*** | Col-0 | − | WT | WT | WT | *crsh-cr4* |  |  |

<sup>a</sup> T-DNA insertion lines described previously (Sugliani et al., 2016). Cas9, presence (+) or absence (−) of the editing construct T-DNA. WT, the line carries the wild-type allele at that locus. n.d., ppGpp not detectable; blank cell, not tested; +, higher than WT (Sugliani et al. 2016).

We next confirmed that the three triple mutants were indeed ppGpp-null mutants. Analysis of the mutation sites indicated that the *rsh23c* mutants carry likely loss-of-function mutations in all three *RSH* genes, except the in-frame *CRSH* deletion in *rsh23c-3*, which the ppGpp measurements below address (Table 1, S1). A shift to darkness is known to rapidly promote a CRSH-mediated transient increase in ppGpp, above a significant RSH2/RSH3-dependent baseline that persists in the absence of CRSH (Ono *et al*., 2020). We used this feature of ppGpp metabolism to identify plants lacking activity in all three RSH synthetases (Fig. 1C). After 30 min dark exposure, high ppGpp levels were detected in the Col-0 and Col-3 *qrt1-2* parental lines as expected. However, no ppGpp could be detected in the three triple mutants. GTP levels were not significantly different between mutants and their parental backgrounds. As this assay reports on both the CRSH-dependent transient and the RSH2/RSH3-dependent baseline, the absence of detectable ppGpp indicates a loss of activity of all three synthetases. These results demonstrate that the three *rsh23c* lines are ppGpp-null mutants.

Nitrogen limitation was previously shown to lead to a drop in the maximal photosynthetic efficiency of photosystem II (Fv/Fm) that is attenuated in low ppGpp lines (Romand *et al*., 2022). To further validate the new *rsh23c* mutants we therefore exposed them to nitrogen limiting conditions (Fig. 1D). Progressive nitrogen limitation on low nitrogen plates led to a drop in Fv/Fm in the wild type lines as previously reported. However, the three *rsh23c* lines showed a significantly attenuated N-limitation response. These results are consistent with a role for ppGpp in acclimation to N-limitation, and demonstrate the robustness of the response in different genetic backgrounds.

### Creation of a set of ppGpp synthetase mutants

The ppGpp-null mutants show whether ppGpp is involved in a process, but not which RSH is responsible. We therefore created mutants for all three double synthetase combinations: *rsh2 rsh3, rsh2 crsh*, and *rsh3 crsh. rsh2 rsh3* doubles were recovered among the segregating progeny during selection of the triple mutants described above, and the others were generated using independent CRISPR/Cas9 vectors bearing guides for *RSH2* and *CRSH*, and *RSH3* and *CRSH*. For this work we constructed the editing vector pDGE1215, which carries an intron-containing Cas9 (*zCas9i*) fused to three prime repair exonuclease 2 (TREX2) for enhanced on-target mutation rates (Ordon *et al*., 2023) under the *RPS5A* promoter, a guide RNA assembly acceptor compatible with both Gateway and MoClo cloning, and two selectable markers, FAST-Red seed fluorescence and BASTA resistance. Mutations were identified by size-shift PCR in the T1, and homozygous lines were isolated and sequenced in subsequent generations.

In each case we selected allele combinations predicted to abolish synthetase function (Fig. 2, Table 1, Table S1). Most alleles carry premature stop codons or whole-gene deletions; the exception is the *rsh3* allele in *rsh3c-1*, where loss of function is predicted from deletion of the transit peptide. Further *rsh3 crsh* lines are being isolated.

**Figure 2.**
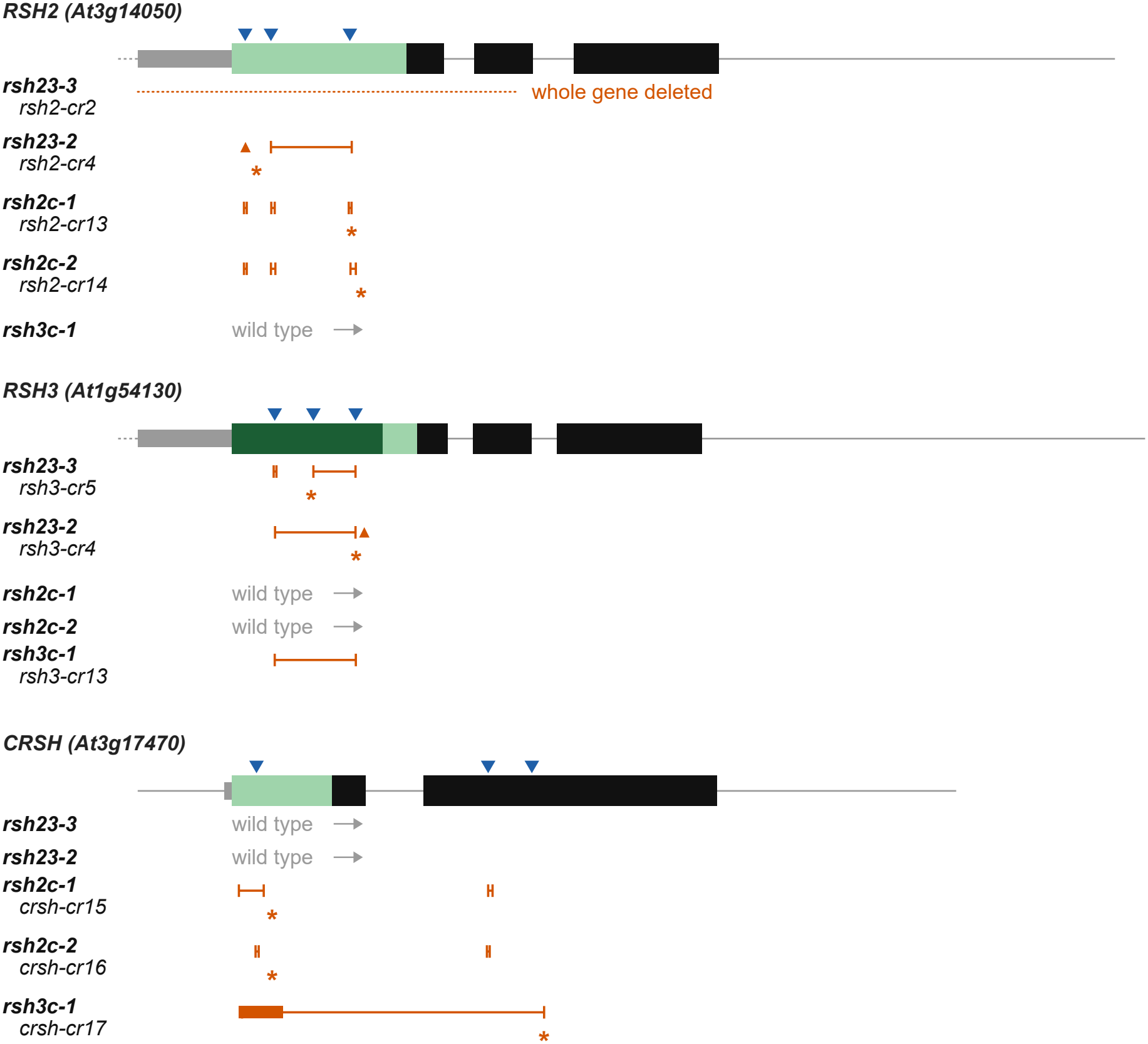
Generation of a set of double mutants by CRISPR–Cas9 editing of *RSH2, RSH3* and *CRSH*. Gene models of *RSH2* (At3g14050), *RSH3* (At1g54130) and *CRSH* (At3g17470), with the alleles carried by each of the five double mutant lines (*rsh23-3, rsh23-2, rsh2c-1, rsh2c-2, rsh3c-1*) shown beneath each gene. Exons are shown as black boxes, UTRs as grey boxes and introns as lines; pale green shading marks the region encoding the N-terminal extension upstream of the catalytic domains, and dark green shading for *RSH3* indicates the experimentally determined chloroplast transit peptide. Blue arrowheads, sgRNA target sites; orange arrowheads, small insertions; orange boxes, larger insertions drawn to scale; orange bars, deletions; asterisks, position of the resulting premature stop codon; grey arrows, loci that remain wild type in that line. Full details of all alleles, including the sequence of each edit, are given in Table S1 and the source data.

Because RSH2 and RSH3 are closely related and are expected to act largely redundantly, single *rsh2* and *rsh3* mutants were not generated here. A single *crsh* mutant, *crsh-cr4*, was generated independently (Fig. S1, Table 1, Table S1), allowing the requirement for CRSH to be tested in a given response. Each of the double mutants retains a single wild-type ppGpp synthetase. Where a phenotype is identified in the ppGpp-null mutants, these lines can therefore be used to establish which synthetase supplies the ppGpp involved, by testing whether the remaining synthetase alone is sufficient. The *rsh23* double and the *crsh* single additionally test whether the RSH2/RSH3 pair and CRSH are required. Functional characterisation of these lines is ongoing, including their response to nitrogen limitation.

### Creation of a series of *rsh1* mutants in Col-0

RSH1 possesses a catalytically inactive ppGpp synthetase domain and an active ppGpp hydrolase domain. In *Arabidopsis*, RSH1 acts as the major ppGpp hydrolase, and *rsh1-1* accumulates higher baseline ppGpp (Sugliani *et al*., 2016). The *rsh1-1* mutant has an exaggerated response to conditions that activate ppGpp biosynthesis. For example, it shows a stronger drop in Fv/Fm than the wild type in response to both nitrogen limitation (Romand *et al*., 2022) and TOR inhibition (D’Alessandro *et al*., 2024). However, the two described *RSH1* mutants are T-DNA insertions in different backgrounds (Sugliani *et al*., 2016; Ono *et al*., 2020). We therefore used the CRISPR/Cas9 strategy described above with three guide RNAs targeting the sequence encoding the N-terminal region (NTR), which lies upstream of the hydrolase domain and contains the predicted chloroplast transit peptide (Fig. 3A). Mutant plants were identified by size-shift PCR in the T1 generation, and homozygous mutants were isolated and sequenced in subsequent generations. We selected alleles predicted to abolish RSH1 function (Fig. 3A, Table 1, Table S1), and in this way obtained three independent *rsh1* alleles in the Col-0 background, *rsh1-cr1, rsh1-cr2* and *rsh1-cr3*. All three are predicted nulls: *rsh1-cr1* through an in-frame deletion removing most of the transit peptide, and *rsh1-cr2* and *rsh1-cr3* through loss of the intron 1 splice acceptor, which in plants leads to intron retention or cryptic splicing rather than exon skipping (Li *et al*., 2019), in each case giving a truncated protein or one lacking the transit peptide.

**Figure 3.**
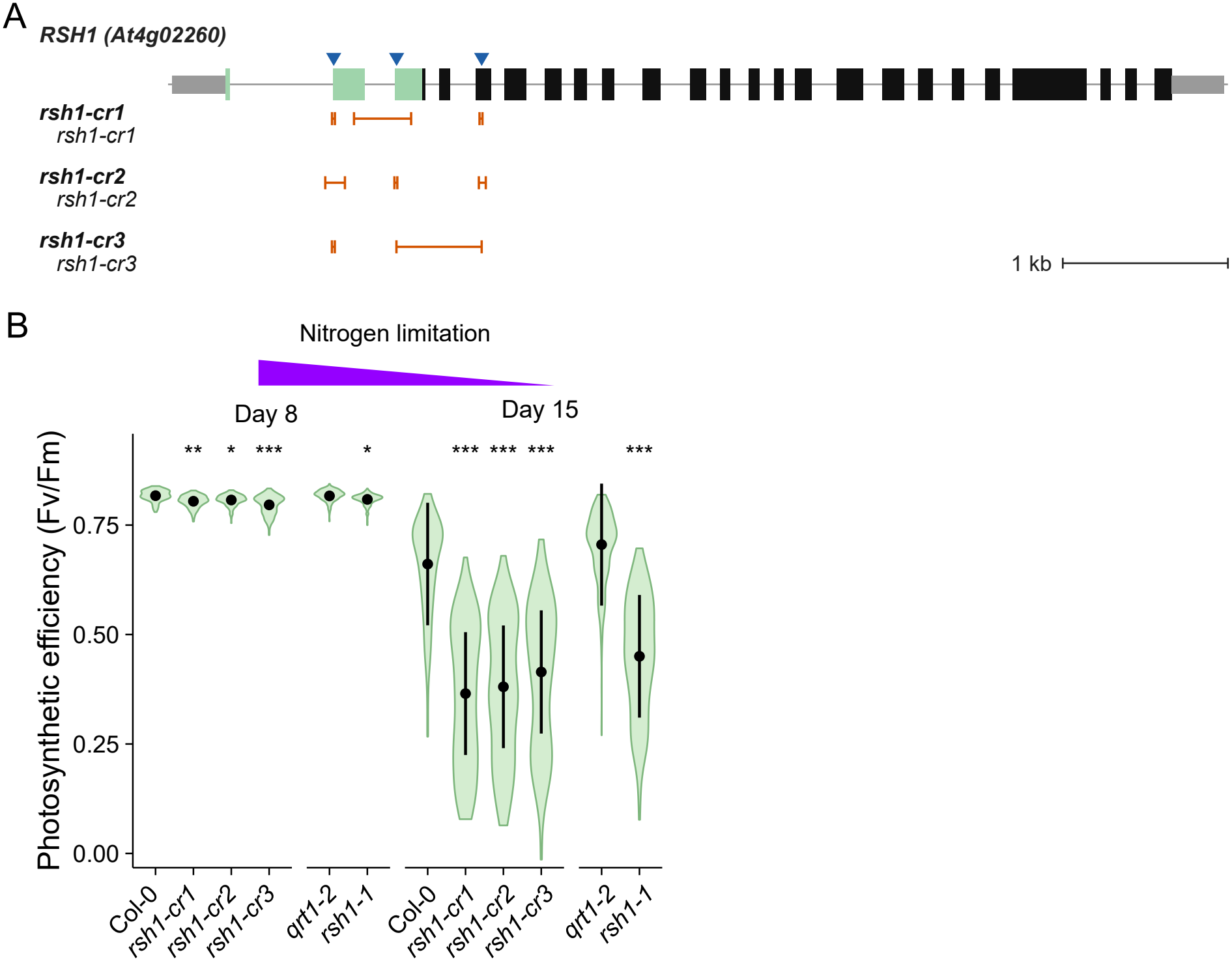
Generation of *RSH1* mutants by CRISPR-Cas9 editing and their photosynthetic responses to nitrogen limitation. (A) Gene model of *RSH1* (At4g02260), with the allele carried by each of the three mutant lines (*rsh1-cr1, rsh1-cr2, rsh1-cr3*) shown beneath. Lines were generated using the construct described in Fig. 1A. Exons are shown as black boxes, UTRs as grey boxes and introns as lines; pale green shading marks the region encoding the N-terminal extension upstream of the catalytic domains. Blue arrowheads, sgRNA target sites; orange bars, deletions; orange arrowheads, small insertions; asterisks, position of the resulting premature stop codon. Full details of all alleles, including the sequence of each edit, are given in Table S1 and the source data. (B) Maximum photosystem II efficiency (Fv/Fm) of plants subjected to nitrogen limitation, measured after 8 and 15 days of growth on nitrogen-limited medium. Violin plots show Fv/Fm values of individual plants (n = 178-187 per genotype and day, from three independent experiments). Black symbols show model-estimated means ± 95% CI (see Methods). Asterisks indicate differences from the parental line on the same day (Col-0 for *rsh1-cr1, rsh1-cr2* and *rsh1-cr3*; *qrt1-2* for *rsh1-1*; Dunnett-adjusted): ns, not significant; \**P* < 0.05; \*\**P* < 0.01; \*\*\**P* < 0.001.

We then tested the response of the three mutants to nitrogen limitation (Fig. 3B). Both wild types (Col-0 and Col-3 *qrt1-2*) showed the characteristic drop in photosynthetic efficiency in response to progressive N-limitation. As previously reported, N-limitation caused a significantly stronger drop in Fv/Fm in *rsh1-1* than in its Col-3 *qrt1-2* background. The new *rsh1* mutants all showed a similar exaggerated response, with a significantly stronger drop in Fv/Fm than the Col-0 control. These results confirm that the three new *rsh1* alleles are *RSH1* loss-of-function mutants.

## Discussion

We provide a complementary set of gene-edited lines for the study of ppGpp metabolism in Arabidopsis. Two independent *rsh23c* lines in Col-0, together with the *rsh23c-3* line in Col-3, allow comparison with the standard wild type and with existing Col-0 resources, as well as an assessment of genotype-specific differences. In combination with the singles and doubles, it is also possible to determine the requirement for specific RSH enzymes in any phenotype.

The lines were generated directly rather than by crossing, so each line typically possesses an independent set of alleles, and a phenotype shared between them is unlikely to arise from co-segregating mutations. The ppGpp-null alleles were validated by direct ppGpp measurement and by nitrogen-limitation experiments, which reproduce the responses previously reported for low-ppGpp lines (Romand *et al*., 2022), supporting both the new lines and the robustness of the response itself. We note that the quadruple *rsh* mutant (Inazu *et al*., 2024) showed damage comparable to that of low-ppGpp lines under nitrogen limitation, although the reported effects on photosynthetic activity appear to differ. This may reflect differences in the growth and treatment conditions, and in the photosynthetic parameters measured.

Several caveats apply, and the collection will be extended as further alleles are isolated and crossed. Off-target effects cannot be formally excluded, although guides with low predicted off-target activity were used and Cas9 expression was restricted to the egg cell in the *rsh23c* and *rsh23* lines. Two independent lines are available for every combination except *rsh3c*, where a single line is currently available and loss of RSH3 function is inferred from predicted mislocalisation rather than truncation. Further *rsh3 crsh* alleles are being isolated. *rsh23c-2* still carries a silenced Cas9 T-DNA and is being crossed to remove it; until a Cas9-free segregant is available this line is less suitable for work requiring additional selection markers. Single *rsh2* and *rsh3* mutants were not generated, since the two enzymes are expected to act largely redundantly, but the editing tools provided here allow them to be made if required.

The lines we describe should also be convenient for downstream applications. Editing frequently produced deletions, so most alleles can be genotyped from the size of a PCR product on a gel. Most lines carry no T-DNA, which leaves the full range of selection markers free for further transformation and avoids transgene silencing. We also provide the editing vectors, so equivalent alleles can be made in other backgrounds, and high-order combinations made directly rather than assembled by crossing over several generations.

## Materials and methods

### Plant growth

Plants were raised on potting soil, with seedlings pricked out into individual pots one week after germination. Plants were grown in a chamber under a 16 h light/8 h dark cycle, at 22°C in the light and 19.5°C in the dark, with LED illumination at 115 μmol photons m^−2^ s^−1^. Watering was twice weekly, and Coïc-Lesaint fertiliser solution was applied once a week.

### Molecular cloning and guide RNA design

Guide RNA target sites were designed using CRISPOR (Concordet & Haeussler, 2018) against the *A. thaliana* TAIR10 genome using the SpCas9 NGG PAM, with two to three guides per gene targeting the 5′ coding region (Table S2). Surveys of off-targeting in plants have found no relevant evidence for editing at sites with four or more mismatches to the guide (Modrzejewski *et al*., 2020; Sturme *et al*., 2022), and whole-genome sequencing of extensively multiplex-edited Arabidopsis lines detected no off-target mutations attributable to SpCas9, including at predicted sites with high CFD scores (Stuttmann *et al*., 2026). Editing constructs were assembled essentially as described previously (Ursache *et al*., 2021).

Oligonucleotides encoding each guide were first introduced into pRU guide RNA acceptor vectors by Golden Gate cloning with *BsmB*I. The guide acceptor vectors were modified here to allow blue–white screening by introduction of a LacZ operon flanked by *BsmB*I restriction sites by Golden Gate cloning after PCR amplification using oligonucleotides BpiI_BsmBI_lacz_fw_i, fw_p and rev. Multiple guide RNA genes were then combined in a second Golden Gate reaction, and the resulting array transferred into editing constructs by Gateway LR cloning.

For construction of pDGE vectors compatible with Gateway cloning for introduction of guideRNA transcription units, a ccdB-Cm^R^ cassette flanked by attR1/2 sites and *Bsa*I and *Bpi*I restriction sites was amplified by PCR using oligonucleotides JS2838/39 and subcloned into pUC57 *via Eco*RV to yield pJOG1492. Subsequently, vectors pDGE1214 (Cas9) and pDGE1215 (TREX2-Cas9) were assembled as previously described (Stuttmann *et al*., 2021; Ordon *et al*., 2023) via *Bpi*I Golden Gate reaction using pJOG1492 instead of pJOG294. Gateway LR cloning was used to mobilize guide RNA arrays into pDGE1215 to generate final plant transformation vectors used in this study.

See Table S3 for the list of vectors produced, full vector sequences are provided in the source data repository.

### Gene editing and selection

Editing constructs were introduced into *Agrobacterium tumefaciens* (GV3101) and used to transform Arabidopsis Col-0 by floral dip. pMCF2 was used to generate the *rsh23c* and *rsh23* mutants, pMCF17 and pMCF18 the *rsh2c* and *rsh3c* mutants respectively, pMCF16 the *crsh* mutants, and pMCF13 the *rsh1* mutants. *rsh23c-3* was generated earlier by editing *CRSH* in the existing *rsh2-1 rsh3-1* double mutant (Col-3 *qrt1-2*; Sugliani et al., 2016), using a superseded *pRPS5A:Cas9* construct co-expressing the silencing suppressor P19 (pM55), and carrying *CRSH* guide RNAs.

Transformed plants were selected using the T-DNA marker cassettes (seed fluorescence, or herbicide resistance). DNA for genotyping was purified from individual plants by the method of Edwards et al. (1991). Plants were genotyped by PCR, using either product size shift or Sanger sequencing of the PCR product depending on the allele; oligonucleotides are listed in Table S4. Editing was efficient, and the desired mutations were usually detected directly in T1 transformants. Homozygous lines were identified by genotyping and Sanger sequencing in subsequent generations. The editing construct T-DNA was removed by out-segregation where possible and its loss confirmed by PCR, since silencing of the selectable marker was frequent; the T-DNA could not yet be removed from *rsh23c-2*.

The alleles carried by each line are listed in Table 1. The lesion in each allele, and its predicted effect on the protein, are listed in Table S1. Candidate off-target sites were not sequenced. No predicted off-target site carried fewer than four mismatches, and alleles of the same gene were recovered from independent transformants. Allele sequences and sequencing chromatograms are provided in the source data.

### Nucleotide measurements

Nucleotides were extracted from four-week-old plants as described previously (Bartoli *et al*., 2020), using an in-house synthesized stable isotope standard for ppGpp. Extracts were analysed by LC-MS/MS on a Nexera UHPLC coupled to an LCMS-8045 triple quadrupole mass spectrometer (Shimadzu). Separation was performed on an Ascentis Express C18 column (Supelco) at a flow rate of 0.3 mL min^−1^. Solvent A was 8 mM hexylamine adjusted to pH 8.5 with acetic acid, and solvent B was acetonitrile. The gradient was as follows: 100% A at 0 min, decreasing linearly to 60% A at 10 min; a wash at 30% A at 12 min; a return to 100% A at 12.5 min; and re-equilibration at 100% A until 30 min. The electrospray ion source was operated in positive ion mode, and nucleotides were detected in multiple reaction monitoring (MRM) mode using the following transitions: GTP, m/z 524.0 → 152.0; ^13^C-GTP, 534.0 → 157.3; ppGpp, 603.8 → 152.1; ^13^C-ppGpp, 613.9 → 157.1. ppGpp and GTP were quantified relative to the ^13^C-labelled internal standards.

### Nitrogen limitation experiments

Nitrogen limitation experiments were performed as described previously (Romand *et al*., 2022). Seeds were surface sterilised with 75% ethanol for 2 min, rinsed in 100% ethanol and dried. They were then sown (64 seeds per plate) on 120 mm square plates containing 45 ml of nitrogen-limiting (−N) medium, in which nitrogen was supplied at 1/25 of the concentration present in 0.5× Murashige and Skoog medium (0.38 mM KNO_3_ and 0.41 mM NH_4_NO_3_, ∼1.2 mM total N), by diluting 0.5× Murashige and Skoog medium into 0.5× Murashige and Skoog medium lacking nitrogen (Caisson Labs). The medium was supplemented with 1% sucrose, 0.5 g l^−1^ MES and 0.4% Phytagel (Merck Sigma-Aldrich), and adjusted to pH 5.7 with KOH. Plates were stratified in the dark at 4°C for 2 days and then transferred to a 16 h light (22°C)/8 h dark (19.5°C) photoperiod under 90 μmol photons m^−2^ s^−1^ LED lighting.

### Chlorophyll fluorescence imaging

Plants were placed in the dark for 20 min and chlorophyll fluorescence was measured using the Fluorcam FC 800-O fluorometer (Photon system Instruments). The maximum quantum yield of PSII (Fv/Fm) was calculated according to the formula: (Fm-Fo)/Fm.

### Data analysis

Analyses were performed in R (R Core Team, 2024) using custom R scripts. FluorCam areas smaller than 30% of the plate median (reflections, detached leaf fragments; threshold set on wild-type plates) were removed. Fv/Fm was analysed with a linear mixed model in R (glmmTMB)(Brooks *et al*., 2017), with line, day and their interaction as fixed effects. Experiment and plate (line within experiment) were random effects, each with a separate variance on each day, since the strength of nitrogen limitation at day 15 differed between experiments; variances estimated as zero were removed. The residual (plant-to-plant) variance was estimated separately for each line and day. Means and 95% confidence intervals were estimated with emmeans (Lenth, 2024), and each line was compared with its parental background on each day using Dunnett’s adjustment, with degrees of freedom based on the number of plates. Plate-to-plate variability, assessed with three *qrt1-2* plates in each of two experiments, was negligible (SD < 0.013 at day 15).

### Use of AI tools

Claude (Anthropic) was used to assist with writing and editing the manuscript text, with developing the R scripts used for data import, statistical analysis and figure drawing, and with checking consistency between the figures, tables and source data. All analyses, scripts and text were checked by the authors, who take full responsibility for the content.

## Data and material availability

Underlying data and analysis scripts are available from Recherche Data Gouv (https://doi.org/10.57745/UNBXUO). The mutant lines described here are being deposited at a stock centre, and in the meantime are available on request. Additional genotypes, intermediate mutant combinations and the most recent lines, including Cas9-free segregants, are available on request from the corresponding author. The editing constructs are available on request.

## Acknowledgements

We thank Julia Bartoli for supplying isotope labeled ppGpp, Didier Bederede for creating benchtop devices for selecting fluorescent seed, and Muriel Reissolet for plant care. Work was funded by the Agence Nationale de la Recherche (ANR-22-CE20-0033, ANR-24-CE13-2215).

## Author contributions

BF conceived the study and supervised the work. PA generated the editing constructs, isolated and characterised the mutant lines, and performed the physiological experiments. CD and YL contributed to the generation and isolation of mutant lines and to the physiological experiments. JS designed and provided the pDGE vectors. BF performed nucleotide extractions and physiological experiments, and MK performed the LC-MS/MS nucleotide measurements. BF analysed the data and wrote the manuscript with input from the other authors. All authors read and approved the final manuscript.

---

**Figure S1.**
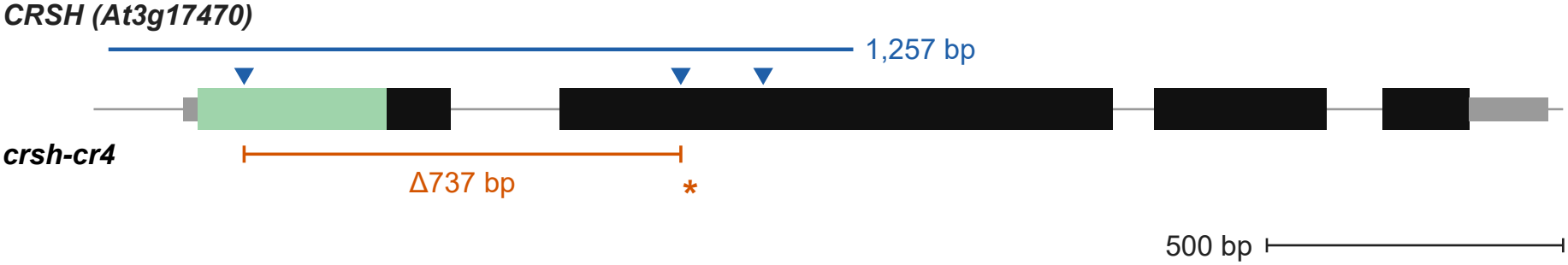
CRISPR–Cas9 deletion allele of *CRSH*. Structure of the *CRSH* gene (At3g17470). Black boxes, coding exons; grey boxes, untranslated regions; lines, introns; green, region encoding the N-terminal extension upstream of the catalytic domains. Blue arrowheads mark the sgRNA target sites. The blue line shows the region amplified for genotyping (1,257 bp in the wild type). In the *crsh-cr4* allele (orange), a 737-bp deletion between the first and second sgRNA sites causes a frameshift and a premature stop codon (asterisk).

